# Codon usage patterns of genes with mRNAs and proteins oscillating with cell cycle

**DOI:** 10.64898/2026.12.10.773161

**Authors:** Nicolas Olaya Sawetyodhin, Kunlakanya Jitobaom, Chompunuch Boonarkart, Prasert Auewarakul, Thanyaporn Sirihongthong

## Abstract

**Background:** Codon usage pattern varies among species. However, even within the same genome, genes are heterogeneous in codon usage patterns. Previous studies showed that some proliferation-related genes have oscillating mRNA levels during cell cycle and associated codon usage patterns according to the oscillating. Oscillation also exists at the protein level, although the oscillation patterns of mRNA and protein were not identical. Whether codon usage plays any role in the protein level oscillation is not known.

**Objectives:** We asked whether codon usage have an association with protein oscillating pattern in the cell cycle.

**Methods:** We analyzed the codon usage patterns of genes with oscillating mRNA and protein levels during cell cycle from previously published databases.

**Results:** Both gene groups with oscillating mRNAs and proteins showed significantly less optimal codon usage than non-oscillating groups. However, while average codon usage pattern of the group with higher mRNA in G1 to S was more optimal than that with higher mRNA in S&G2/M to G2/M&G1 as previously shown, genes with higher protein levels in these phases did not show a significant difference in codon usage.

**Conclusion:** This suggests that although codon usage may affect translation rate, it may not be sufficient to determine the proteomic oscillation pattern and that other mechanisms may regulate the mRNA-protein delay.

## Introduction

There are 61 triplet codons encode for 21 different amino acids, therefore most amino acids are encoded by multiple synonymous codons [1, 2]. Certain synonymous codons are expressed more frequently than others resulting in specific codon usage bias [1, 2]. Foreign genes with unmatched codon usage are poorly expressed, while codon optimization to match that of the host species can dramatically improve protein expression [3]. Mutational bias and translational selection are the main causes of codon usage bias. Mutational bias affects nucleotide composition and directly affects codon usage [4]. Concentrations of iso-acceptors tRNA vary and codons with abundant tRNA are translated efficiently [5]. Strong correlation between codon usage and iso-acceptor tRNA abundance was reported [6] suggesting that codons are selected to match with tRNA abundance [7]. Previous studies suggested that codon usages in eukaryotes are mainly driven by mutational pressure and local GC-content [8, 9]. In contrast, codon usage of prokaryotes is driven mainly by translational efficiency [5, 10].

Previous studies showed that proliferation-related human genes had poorer codon usage, whereas differentiation-related genes used more optimal codons [11]. Amongst genes expressed in proliferating cells, some had their protein and mRNA levels oscillating during G1, S, G2, and M phases. Genes with higher mRNA levels in G2 or M had poorer codon usage comparing to genes with higher mRNA levels in G1 and S [12]. This corresponds with increasing tRNA abundance in G2/M, which is believed to promote translation of non-optimal codons. Oscillation of protein levels during cell cycle has also been described. Interestingly, oscillation patterns of proteins and mRNA levels across different genes were not identical and there were various delays between mRNA and protein. It is not known whether there is a difference in codon usage among genes with different oscillating protein patterns and whether codon usage plays any role in the mRNA-protein delay.

## Methods

### Codon usage analysis and statistical testing

Relative synonymous codon usage (RSCU) values of protein coding sequences of 20,190 human genes from our previous study were used [13]. Principal component analysis (PCA) was performed to summarize 59 RSCU values of each gene into 2 principal components (PC1 and PC2) using SPSS version 16 (SPSS Inc., Chicago, Ⅲ., USA). A list of genes with oscillating mRNA and protein levels was obtained from a previous report [12]. PCA results of 7,891 and 6,851 genes with oscillating mRNA and oscillating protein levels, respectively, were plotted. Codon usage patterns of each group were compared by multivariate analysis of variance (MANOVA) using SPSS version 16. Percentage of GC-content at third codon position (%GC3), effective number of codons (ENC) value, and codon adaptation index (CAI) of genes were calculated by CAIcal server (http://genome.urv.es/CAIcal) [14], and Kazusa’s human codon usage table was used as reference [15]. All plots were generated using GraphPad Prism7 (GraphPad software, Inc., CA). Protein to mRNA ratios of each human gene were calculated using mRNA level and protein abundance in G1, S and G2 phases from a previous report [12].

### Gene Ontology (GO) enrichment analysis

The genes in each group were analyzed for GO enrichment using a web-based tool ShinyGO 0.80 (http://bioinformatics.sdstate.edu/go/) [16]. The overrepresented GO terms in the biological process were analyzed with a false discovery rate (FDR) cut-off 0.05 and the species set of *Homo sapiens*.

## Results

Although the overall shapes of PCA plots of oscillating mRNA, oscillating protein and non-oscillating groups were not markedly different, the distribution of genes within the plots showed statistical significances between oscillating and non-oscillating mRNA groups and between oscillating and non-oscillating protein groups (p<0.001) (Fig 1). In our previous study, genes located on the left of the PCA had more optimal codon than on the right [13]. Oscillating groups contained more genes on the right half (55.71% of genes with oscillating mRNA and 57.39% genes with oscillating protein), whereas non-oscillating groups contained more genes on the left half (54.67% of genes with non-oscillating mRNA and 53.11% genes with non-oscillating protein), especially on the far left-lower areas (Fig 1). The oscillating genes were located more to the right of the PCA plot indicating their poorer codon usage. This is in accordance with previous reports showing that proliferation/cell cycle related genes had poorer codon usage comparing to genes associated with differentiation [11]. To support this, the CAI of randomly selected genes in both oscillating groups were calculated. High CAI is an indicator of optimal codon [17]. The PC1-CAI plot showed that genes located on the right had lower CAI than genes with negative PC1 locating on the left (Supplementary fig.1). In both oscillating groups, genes with positive PC1 also showed lower codon usage bias than genes with negative PC1 (Supplementary fig.2).

**Figure. 1.**
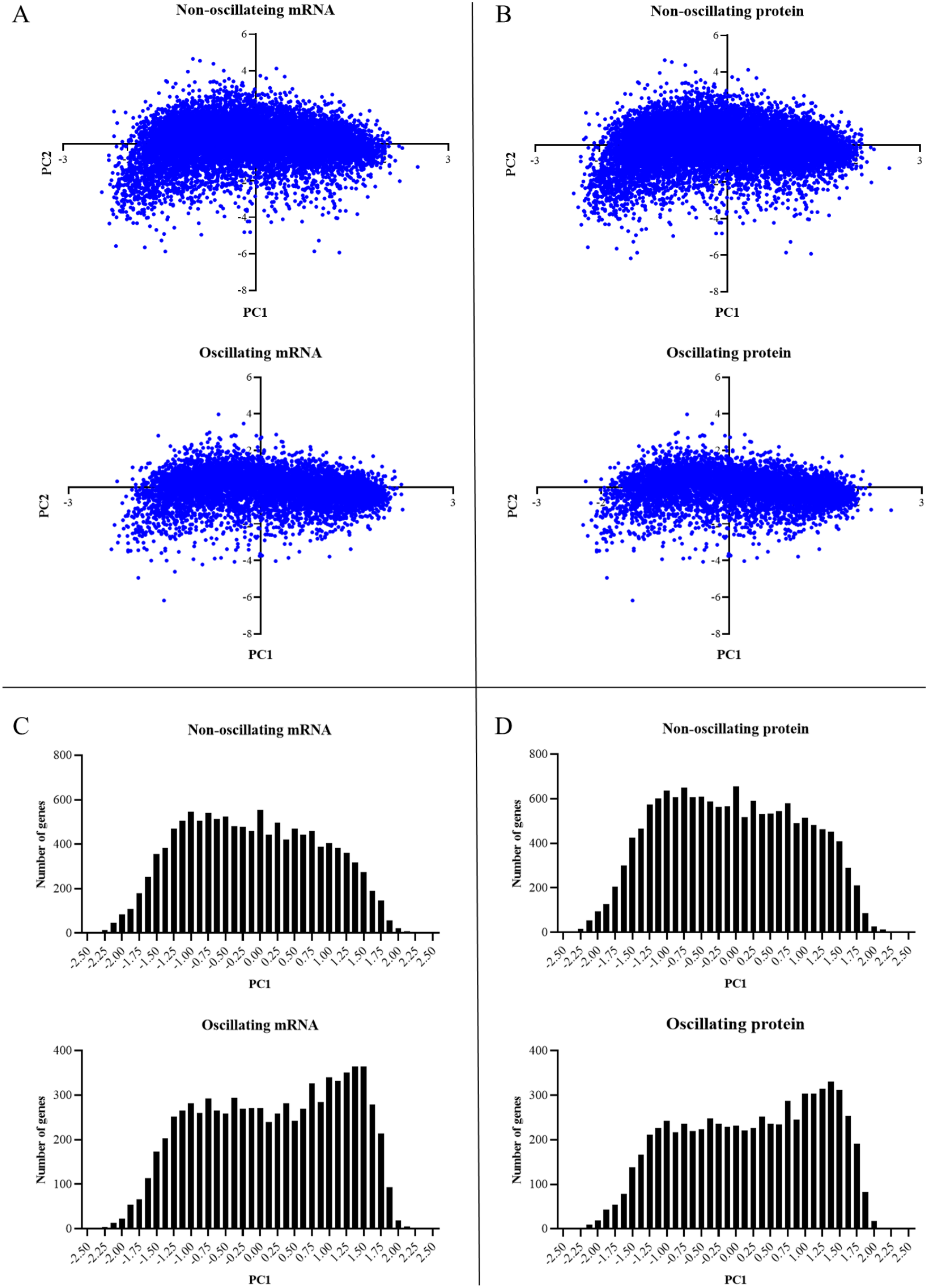
PCA plots and Histograms of genes with/without oscillating mRNA levels or protein abundant during cell-cycle. (A) PCA plots of genes with/without oscillating mRNA levels, (B) PCA plots of genes with/without oscillating protein abundant, (C) Histograms showing number of genes with/without oscillating mRNA levels according to PC1, (D) Histograms showing number of genes with/without oscillating protein abundant according to PC1. The non-oscillating genes were obtained by subtracting the oscillating gene sets from the total gene plot obtained from a previous study for both protein and mRNA [12, 13].

To compare codon usage patterns between oscillating and non-oscillating groups, average RSCU values of each codon were subtracted between the groups. RSCUs of A/T-ending codons were higher in oscillating group, whereas those of G/C-ending codons were higher in non-oscillating groups (Supplementary fig.3A-3B). This indicated that non-oscillating groups used relatively more optimal codons. Although the specific codon usage patterns of overall genes between oscillating and non-oscillating groups showed rather small differences, their codon usages differed in the distribution of genes on the PCA plot and histograms (Fig.1). Therefore, it is conceivable that only codon usages of genes with highest density on the histograms of each group contributed to the codon usage difference and may have functional consequences. To clarify this, RSCU of genes in the peak area on the right of histograms of oscillating groups were compared to those of genes in the peak area on the left of histograms of non-oscillating groups, and to those of oscillating genes in the corresponding peak area on the left. As shown in supplementary figure 3C-3D, the codon usage patterns of genes in the peak areas between oscillating and non-oscillating groups showed similar trend to the observed difference of the overall genes but with much larger differences. This similar trend was also observed between oscillating groups with optimal (right-side) and non-optimal codon (left-side) (Supplementary fig.4).

Based on a previous report, genes were classified into 6 oscillating mRNA or protein groups: group 1 with peaked mRNA or protein levels in the G1 phase, group 2 in G1/S phase, group 3 in S phase, group 4 in S and G2/M phases, group 5 in G2/M phase, and group 6 genes in G2/M and G1 phases [12]. The PCA plots showed that only oscillating-mRNA group 2 had more genes located on the left-half, while the others had more genes located on the right-half, indicating poorer codon in most of oscillating groups (Fig. 2). To observe effect of GC-content, ENC-GC3 plots showed similar pattern with most genes located below expected curve (Supplementary fig. 5), suggesting that selection pressure has similar role for all groups.

**Figure. 2.**
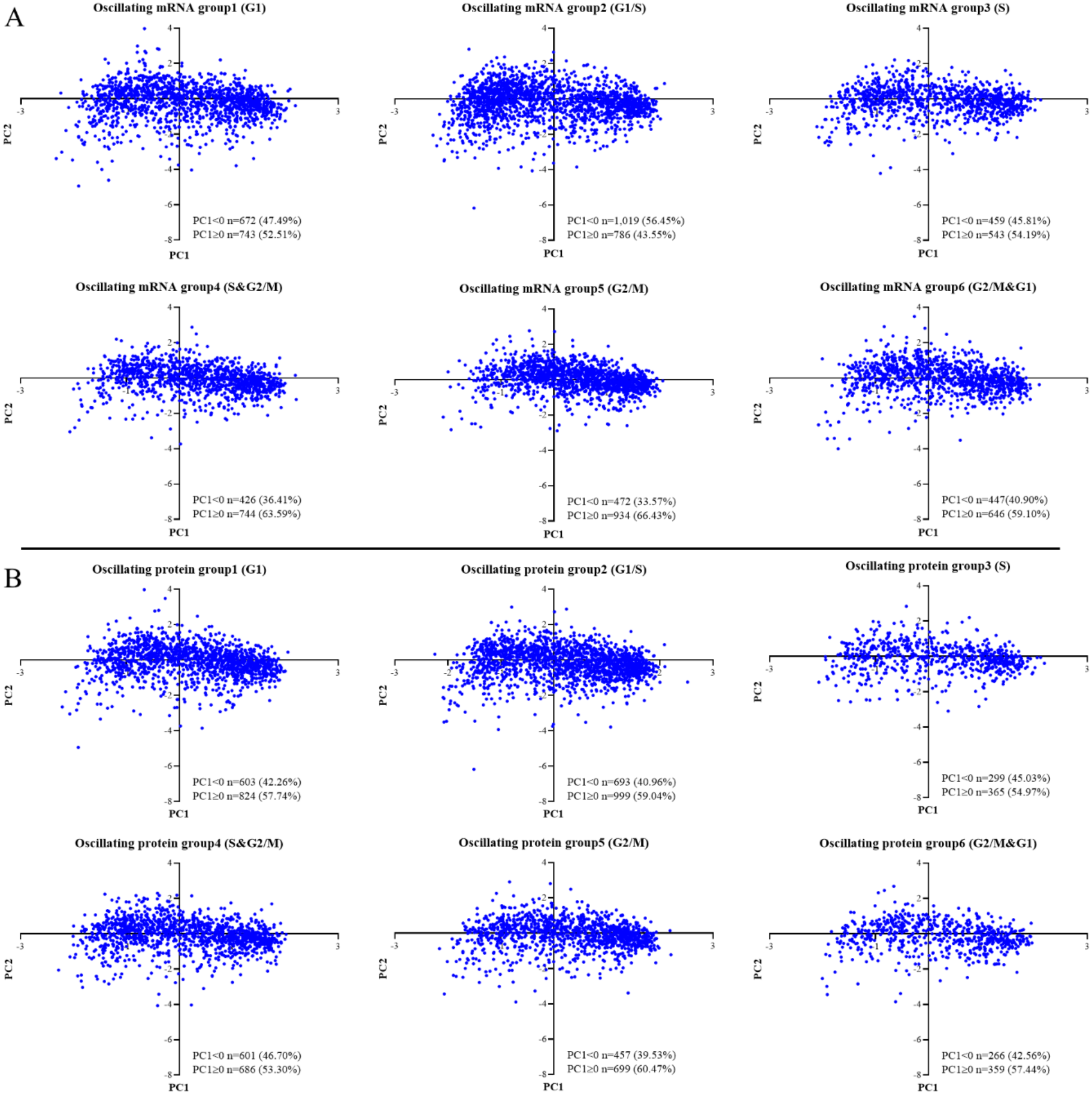
PCA plots of genes with oscillating mRNA levels or protein abundant during cell-cycle. (A) with oscillating mRNA levels, (B) with oscillating protein abundant. Genes were divided into 6 groups: group 1 (G1 phase), group 2 (G1/S phases), group 3 (S phase), group 4 (S and G2/M phases), group 5 (G2/M phase), and group 6 (G2/M and G1 phases)

It was previously shown that genes with high mRNA expression in G2 had poorer codon usage comparing to genes with high mRNA levels in G1 [12]. Increasing in total tRNA abundance and its facilitation of non-optimal codon translation in G2 was proposed to explain the increased expression in G2 [8, 18]. Accordingly, the mRNA-oscillating group 1 to 3 (G1 to S) contained more genes on the left-half of PCA plot and showed significantly different codon usage from group 4 to 6 (S&G2/M to G2/M&G1) (p<0.001) (Fig. 2A). In contrast, significant difference in codon usage pattern between protein-oscillating group 1 to 3 and 4 to 6 was not observed (p=0.0072) (Fig. 2B).

Despite the trend toward poorer codon usage, all oscillating groups contained both optimal and poor codon usage genes, especially mRNA-oscillating group 2 with an apparently bimodal distribution (Fig. 2A and Supplementary fig.6). It was previously shown that genes with optimal and poor codon usage are enriched for GO terms related to differentiation and proliferation, respectively [11]. We therefore performed GO enrichment analyses on these oscillating genes. Each of the group 1-6 of both mRNA and protein oscillation showed enriched GO terms related to functions expected for the cell cycle phase, for example ribosome biogenesis in G1, DNA replication in S, DNA repair in G2, and mitotic nuclear division in M (Supplementary fig. 7 and 8). When genes of all oscillating mRNA and protein groups in the left (optimal codon) and right (poor codon) quadrants were analyzed, the optimal codon groups were enriched for intracellular transport, macromolecule and organelle localization, regulation of metabolic process and other related terms; whereas the non-optimal codon groups were enriched for RNA processing, DNA metabolic process, chromosome organization, cell cycle process, protein localization, protein modification and other related terms (Fig. 3). This suggests that the nature of codon usage-related regulation may be different among functional groups with similar oscillating patterns.

**Figure.3.**
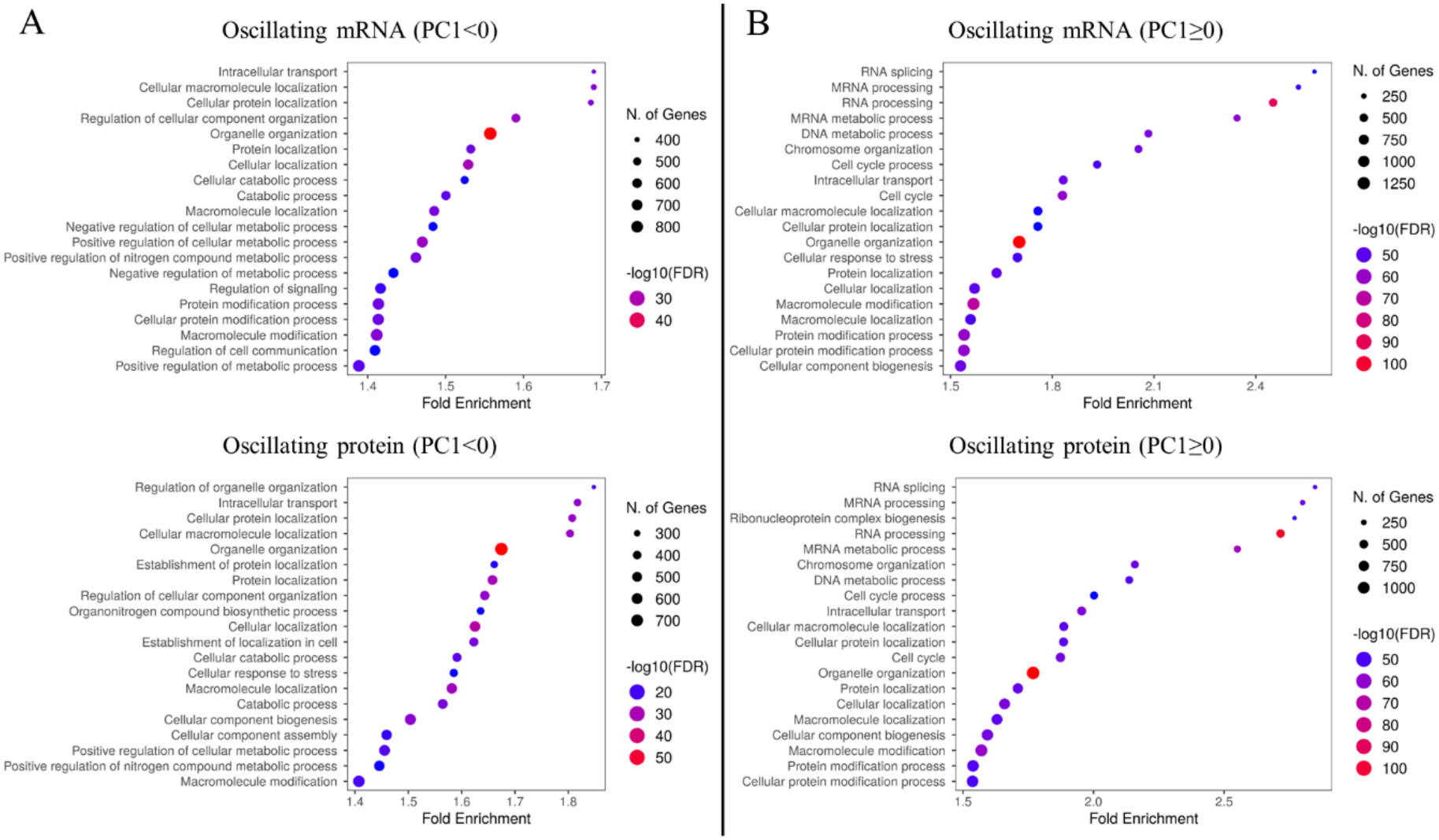
Gene ontology (GO) enrichment analysis of genes with oscillating mRNA or protein levels during cell-cycle. (A) GO enrichment analysis of genes that located on the left half of PCA plot, (B) GO enrichment analysis of genes that located on the right half of PCA plot.

To explore functional effect of genes with different codon usages, protein to mRNA ratios of oscillating genes in the peak area on right of the histograms and oscillating genes in the corresponding peak area of non-oscillating groups on the left were calculated. As shown in supplementary figure 9, genes with non-optimal AT-rich codons showed continuously increased protein/mRNA ratio from G1 through S to G2, while genes with optimal GC-rich codons showed a prominent increase in the ratio from S to G2. This suggests a difference in the translation regulation between the two groups during cell cycle progression.

## Discussion

Implication of codon usage in gene expression and functional group is evidenced by the difference in codon usage between proliferating-related and differentiation-related genes [11] and supported by our finding of the difference in codon usage between oscillating and non-oscillating groups and the GO terms enriched in optimal and non-optimal codon usage groups. Lack of difference in codon usage among protein-oscillating groups despite the observed difference in mRNA-oscillating groups suggests that codon-specific translational efficiency may not be sufficient to cause protein oscillation pattern. Other mechanisms regulating protein levels including other translational controls and protein turnover may play more dominant roles.

The increase in tRNA abundance in G2 phase may explain the increased protein/mRNA ratio from S to G2 phase, while increasing of protein/mRNA ratio from G1 to S phase may cause by some other mechanisms such as tRNA modification. It was previously debated whether efficient translation of non-optimal codons is facilitated by tRNA modifications, which specifically enhance translation of certain codons, or non-specifically by increased abundance of tRNA during cell cycle [19]. The lack of the sharp increase in the protein/mRNA ratio from S to G2 in the non-optimal codon group suggests that their translation might not be enhanced by the increase in tRNA abundance in G2 in the same manner as for genes with optimal codons. The continuous increase in the ratio throughout cell cycle progression in the non-optimal codon group suggests their translational might instead be mainly enhanced by tRNA modification, which may start from the S phase. The role of tRNA modification in the S phase is supported by a recent report showing that a tRNA modification was a checkpoint for histone synthesis, which normally takes place in the S phase [19].

### Conclusion

This analysis showed that genes with oscillating protein levels used relatively more non-optimal A/T-ending codons, but the lack of codon usage difference among different subgroups within the oscillating protein group suggests that translational speed is not sufficient to explain the mRNA-protein delay among phases of cell cycle. On the other hand, the enriched GO terms in optimal and non-optimal codon groups of the oscillating genes suggest that codon usage and codon-specific regulation may also play a role in regulation of genes in relation to their functions, and the different of protein/mRNA changes during phases of cell cycle suggest that translation of genes with optimal and non-optimal codons may be differently regulated. Further studies are needed to fully understand this complex interaction.

## Author contributions

N.O.S.: formal analysis, writing-original draft, K.J.: formal analysis, writing-original draft, C.B.: formal analysis, writing-original draft, P.A.: conceptualized, funding acquisition, writing-review and editing, T.S.: formal analysis, visualization, writing-review and editing. All authors read and approved the final manuscript.

## Acknowledgments

This study was financial supported by National Science and Technology Development Agency, Thailand (NSTDA: The Chair Professor Program P-20-52262), National Research Council of Thailand (NRCT: grant number N42A670585) and partly supported by Faculty of Medicine Siriraj Hospital, Mahidol University, Thailand. The funders had no role in study design, analysis and interpretation, or in manuscript writing.

## Data sharing statement

All data generated or analyzed during the present study are included in this published article.

