## Supplementary figure 1-9 for "Codon usage patterns of genes with mRNAs and proteins oscillating with cell cycle"

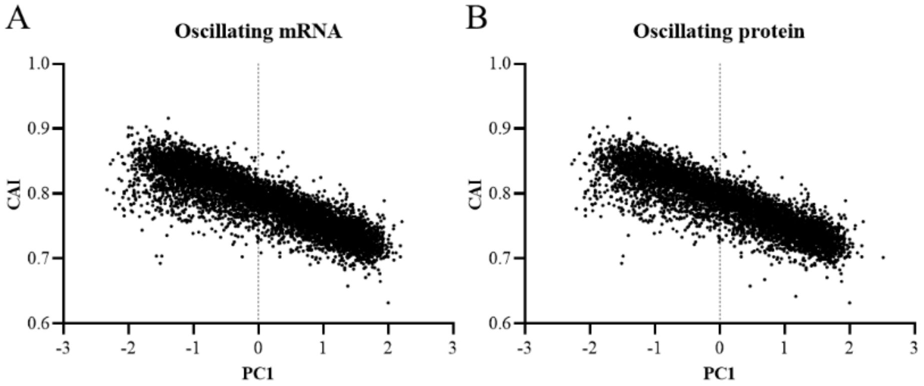


**Supplementary figure.1 PC1-CAI plot of genes with oscillating mRNA levels or protein abundant during cell-cycle.** (A) with oscillating mRNA levels, (B) with protein abundant.

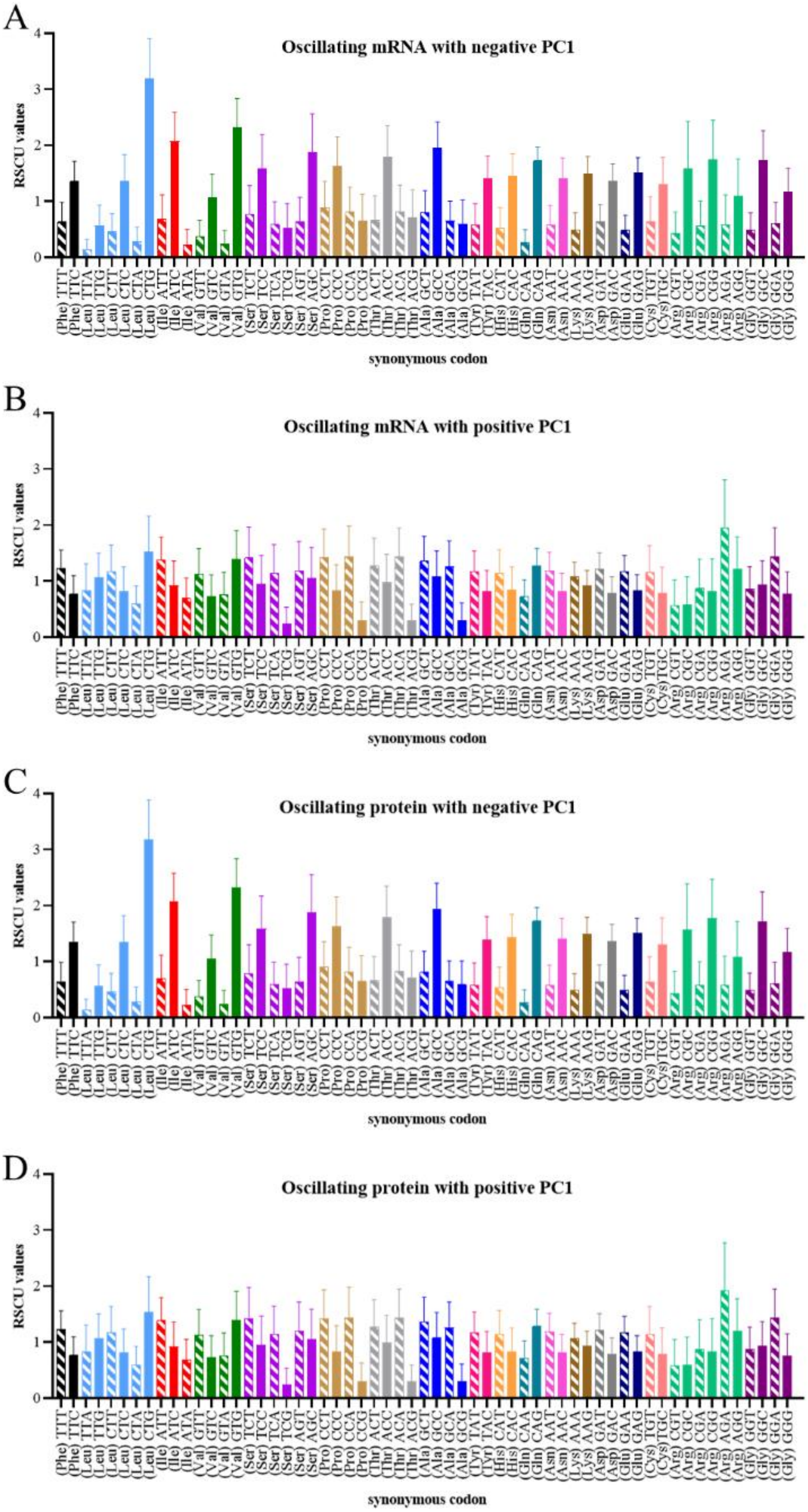


**Supplementary figure.2 RSCU values of genes with oscillating mRNA levels or protein abundant during cell-cycle.** (A) with oscillating mRNA and negative PC1, (B) with oscillating mRNA and positive PC1, (C) with oscillating protein and negative PC1, (D) with oscillating protein and positive PC1. Different colors indicate different amino acids. All plain colors represent G/C-ending codon, while colors with white strip represent A/T-ending codon.

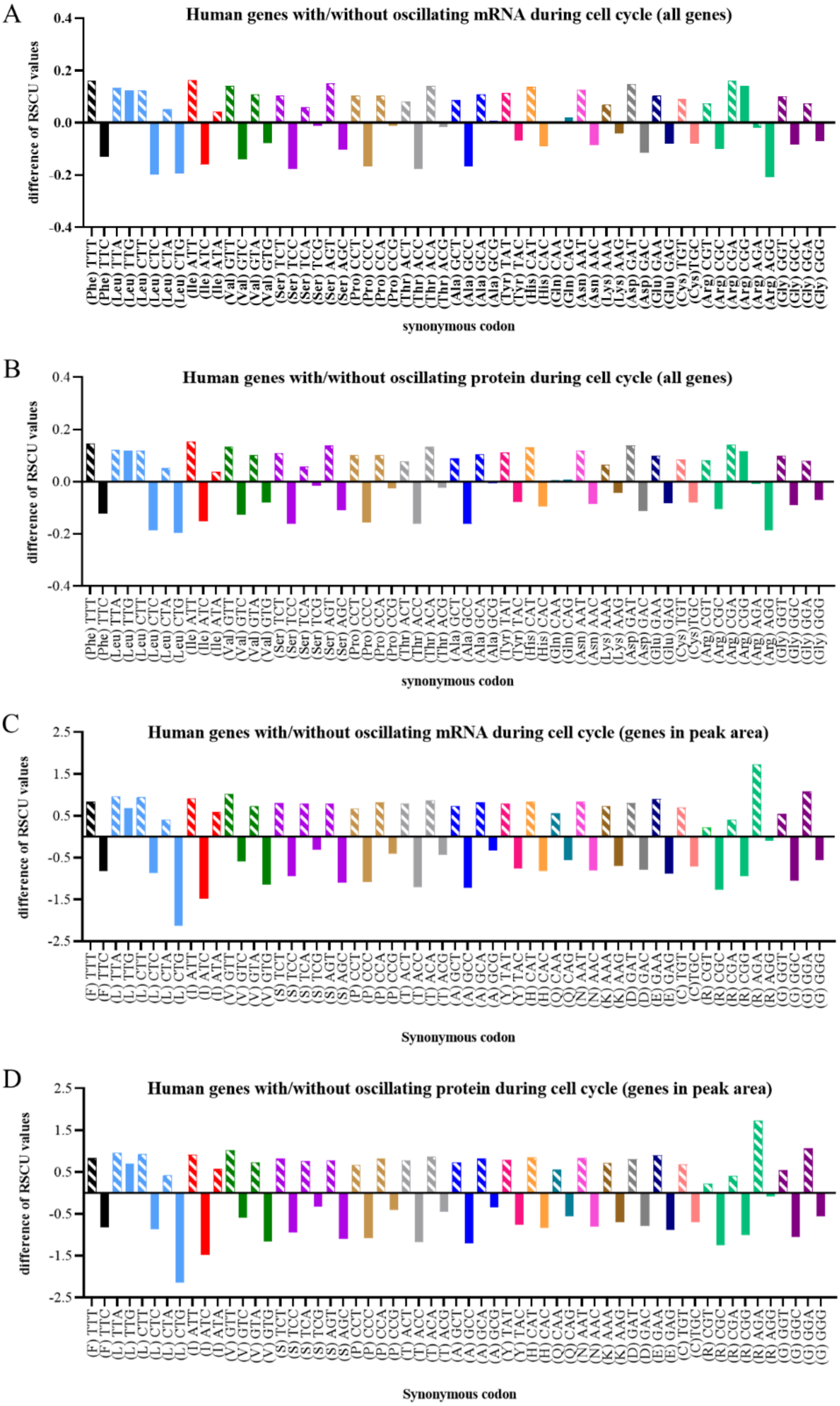



**Supplementary figure.3 Difference of average RSCU values of genes between oscillating and non-oscillating groups**. (A) between genes with/without oscillating mRNA levels, (B)

between genes with/without oscillating protein abundant, (C) between genes with/without oscillating mRNA levels using genes located in the peak area of the histograms, (D) between genes with/without oscillating protein abundant using genes located in the peak area of the histograms. Different colors indicate different amino acids. All plain colors represent G/C-ending codon, while colors with white strip represent A/T-ending codon.

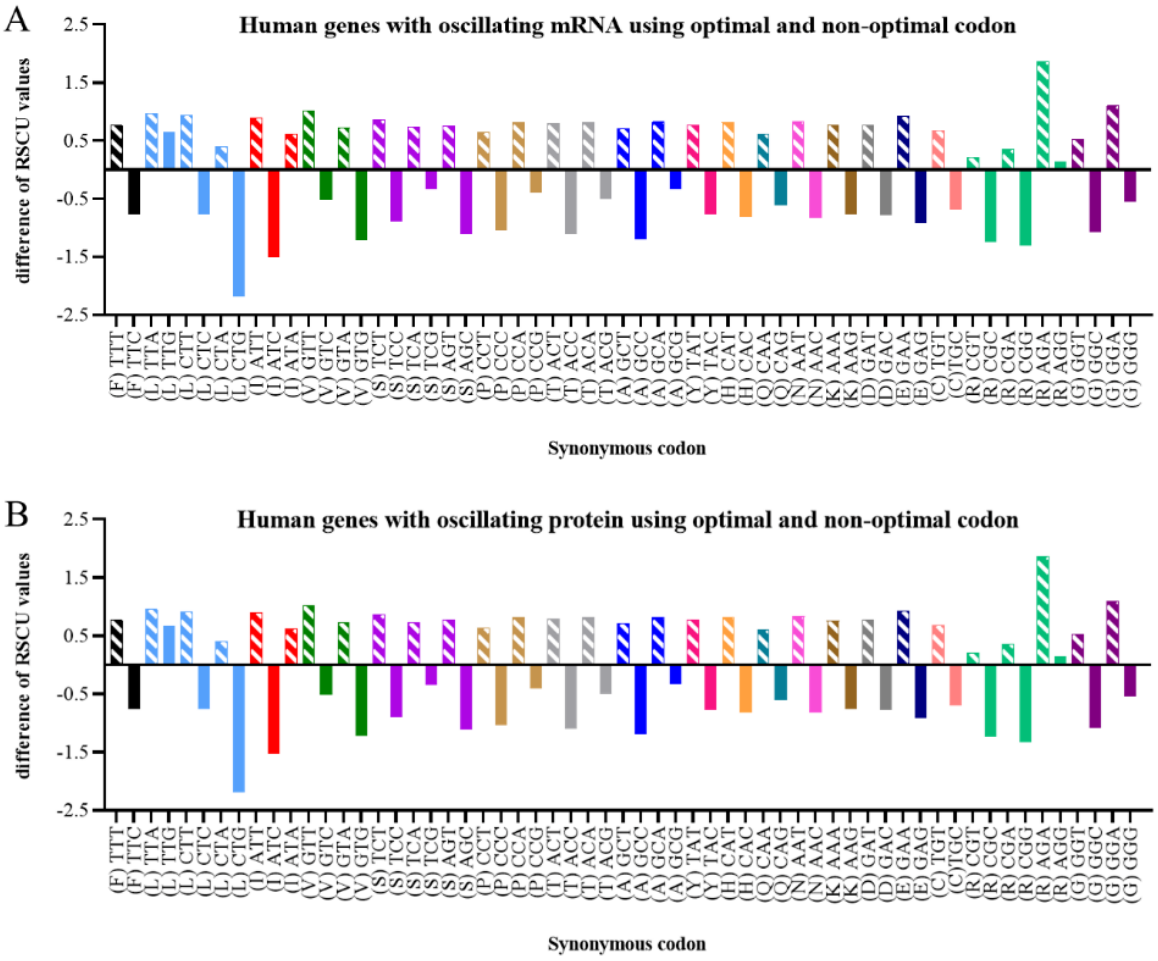


**Supplementary figure.4 Difference of average RSCU values of oscillating genes with different codon usage.** (A) between genes with oscillating mRNA using optimal and non-optimal codon, (B) between genes with oscillating protein using optimal and non-optimal codon. Oscillating genes located in similar area to the peak area of the histograms of non-oscillating groups were representative of genes with optimal codon usage, while oscillating genes located in the peak area of the histograms of oscillating groups were representative of genes with non-optimal codon usage. Different colors indicate different amino acids. All plain colors represent G/C-ending codon, while colors with white strip represent A/T-ending codon.

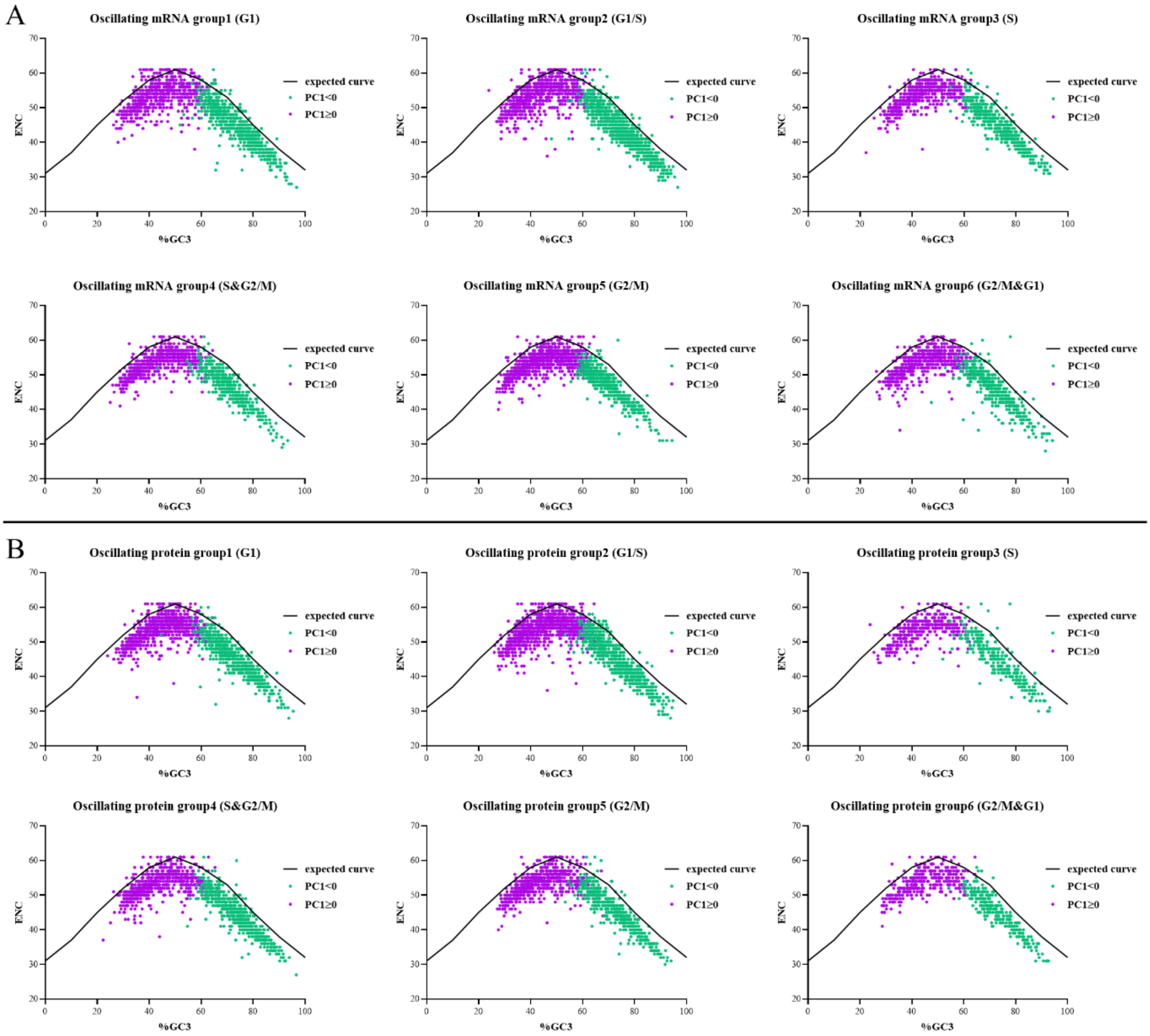



**Supplementary figure.5 ENC-GC3 plots of genes with oscillating mRNA levels or protein abundant during cell-cycle.** (A) with oscillating mRNA levels, (B) with oscillating protein abundant.

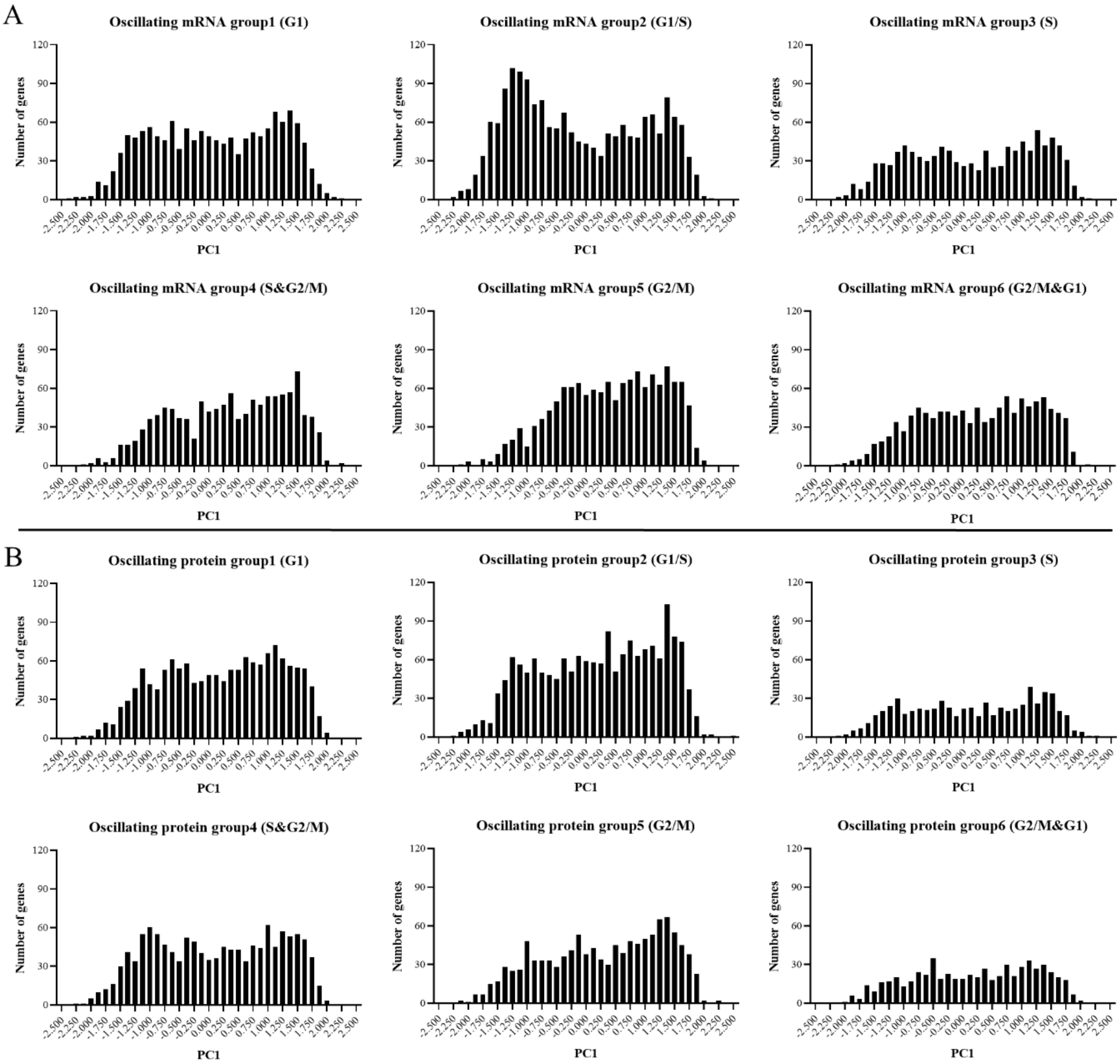



**Supplementary figure.6 Histograms showing number of genes according to PC1 in each oscillating groups.** (A) with oscillating mRNA levels, (B) with oscillating protein abundant.

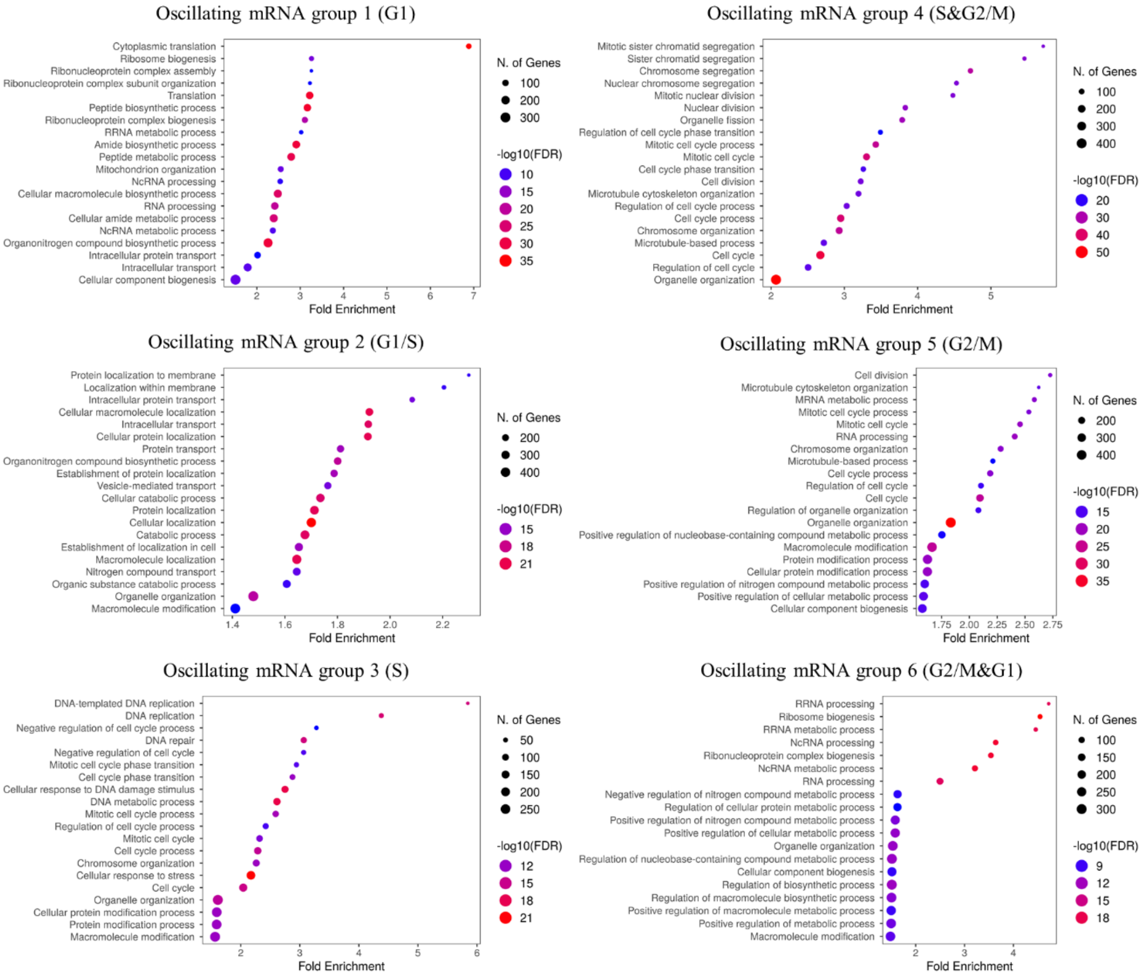


**Supplementary figure.7 Gene ontology enrichment analysis of genes in each oscillating mRNA groups (group 1-6).**

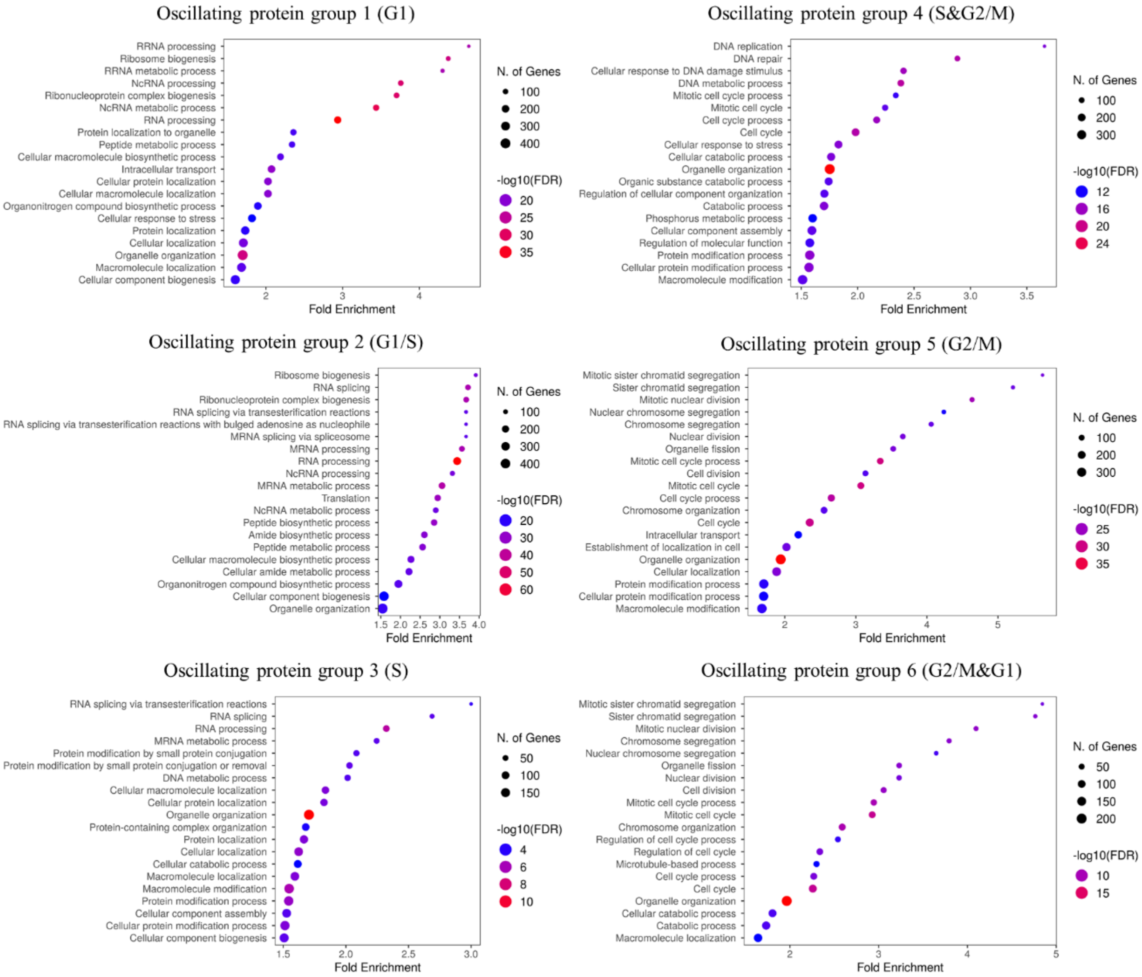



**Supplementary figure.8 Gene ontology (GO) enrichment analysis of genes in each oscillating protein groups (group 1-6).**

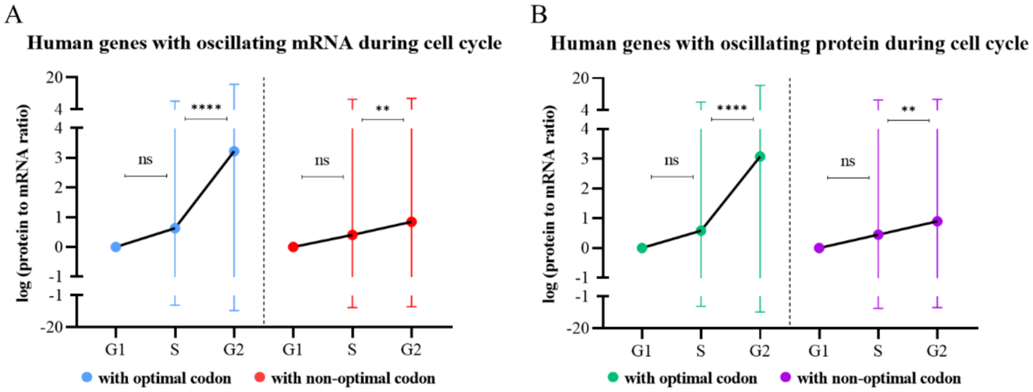


**Supplementary figure.9 Protein/mRNA ratios of oscillating genes with different codon usages in each cell cycle phase.** Protein/mRNA ratios of oscillating genes in G1, S and G2 phases were calculated using mRNA level and protein abundance in each phase from a previous report [12] (A) genes with oscillating mRNA using optimal and non-optimal codon, (B) genes with oscillating protein using optimal and non-optimal codon. Oscillating genes located in similar area to the peak area of the histograms of non-oscillating groups were representative of genes with optimal codon usage, while oscillating genes located in the peak area of the histograms of oscillating groups were representative of genes with non-optimal codon usage. Averages of protein/mRNA ratios in each phase were compared using one-way ANOVA (p-value $< 0.05$).
